# rVSV-EBOV provides rapid, partial cross-protection against lethal Bundibugyo virus infection

**DOI:** 10.64898/2026.12.13.773706

**Authors:** Jordan Wight, Wenguang Cao, Guodong Liu, Sarah J. Medina, David Lu, Kevin Tierney, Kimberly Azaransky, Logan Banadyga

## Abstract

We evaluated the speed with which rVSV-EBOV vaccination conferred heterologous protection against Bundibugyo virus infection in the uniformly lethal ferret model. Vaccination resulted in significant but partial survival when administered 14 or 3 days prior to challenge, and it extended time to death in all other animals. These data underscore the cross-protective efficacy of rVSV-EBOV and suggest that the vaccine may be useful in contexts where rapid protection is required.

## MAIN TEXT

The ongoing outbreak of Bundibugyo virus (BDBV) in the Democratic Republic of the Congo (DRC) surpassed 12,000 confirmed cases as of 2 December 2026 and is currently the second largest filovirus outbreak on record^1^. The last filovirus to cause an outbreak of this magnitude was Ebola virus (EBOV), when it infected nearly 30,000 people and killed over 11,000 in West Africa from 2013-2016^2^. That outbreak accelerated efforts to develop countermeasures against EBOV, which ultimately led to the approval of a highly effective recombinant vesicular stomatitis virus (rVSV) vaccine expressing the EBOV glycoprotein (GP), known as rVSV-EBOV (tradename Ervebo, Merck). Unfortunately, there are currently no available vaccines specifically for BDBV disease (BVD), though several are currently under development and undergoing clinical trials.

Several retrospective serological studies have shown that humans and animals vaccinated with rVSV-EBOV generate antibodies that cross-react with BDBV GP^3–5^. Furthermore, emerging evidence from the current outbreak suggests that individuals infected with BDBV but previously vaccinated with rVSV-EBOV may experience better outcomes than unvaccinated individuals^6^, supporting the idea that this vaccine may provide some degree of cross-protection in humans. Animal studies have yielded similar conclusions, with two studies using the non-uniformly lethal nonhuman primate (NHP) model of BDBV infection demonstrating partial cross-protection against lethal disease following rVSV-EBOV vaccination^7,8^. More recently, our group found that a single dose of rVSV-EBOV administered 28 days before infection conferred 100% cross-protection from disease and death in ferrets^9^. Given that BDBV causes uniformly lethal disease in ferrets that closely recapitulates severe human disease^10^, these animals may offer a more stringent model for countermeasure evaluation than NHPs.

Ervebo is currently being evaluated in the DRC under two clinical trials: BRAVO (NCT07903350), a prospective cohort study, and Tumaini (NCT07842107), a randomized, blinded study. Since 27 August 2026, the vaccine has also been offered to healthcare and frontline workers in the DRC under non-trial research protocols^11^. As a complement to these efforts, it is critical to better understand the timing of vaccine-induced cross-protection, particularly in the context of outbreak vaccination strategies, where a ≥28 day vaccination interval may not be possible. To this end, we vaccinated ferrets with rVSV-EBOV and then challenged them with a lethal dose of BDBV after an abbreviated duration of either 14 or 3 days to evaluate the speed with which this vaccine is able to provide cross-protection.

A shortened interval between vaccination with rVSV-EBOV and challenge with BDBV still provided statistically significant—albeit partial—protection against lethal BVD, with 50% (3/6) of the 14-day animals and ∼33% (2/6) of the 3-day animals surviving infection (**Fig. 1a**, *P* = 4.5 x 10^-13^ and 4.1 x 10^-8^, respectively). Although the survival outcome did not differ significantly between the two vaccination cohorts (**Fig. 1a**, *P* = 0.22), the surviving animals experienced distinct disease progression depending on when they were vaccinated. The three surviving animals vaccinated 14 days before challenge experienced only mild disease before recovering (**Fig. 1b**). In contrast, the two surviving animals that were vaccinated 3 days before challenge developed severe disease (**Fig. 1b**) characterized by weight loss, fever, thrombocytopenia, perturbed blood biochemistry, including hypoalbuminemia, and a robust cytokine response (**Extended Data Fig. 1-4**). These animals only began to recover around 21 days post-infection (DPI) and remained below their pre-infection body weight at study endpoint (**Extended Data Fig. 1a**). Consistent with the difference in disease severity, survivors in the 3-day group had higher viral RNA loads in the blood (**Fig. 1c**) and swab (**Extended Data Fig. 5**) samples at nearly all timepoints compared with those in the 14-day group, although RNA levels in all survivors were generally low (<1000 copies/µL). By the end of the study (28 DPI), viral RNA was not detected in samples from three of the five survivors and was very low in the remaining two. Notably, infectious virus was only detected in the serum of a single survivor (animal 210F) at 6 DPI (**Fig. 1d**). Viral RNA levels in tissues collected at study endpoint were similarly low among all surviving animals (**Extended Data Fig. 6**).

**Fig. 1.**
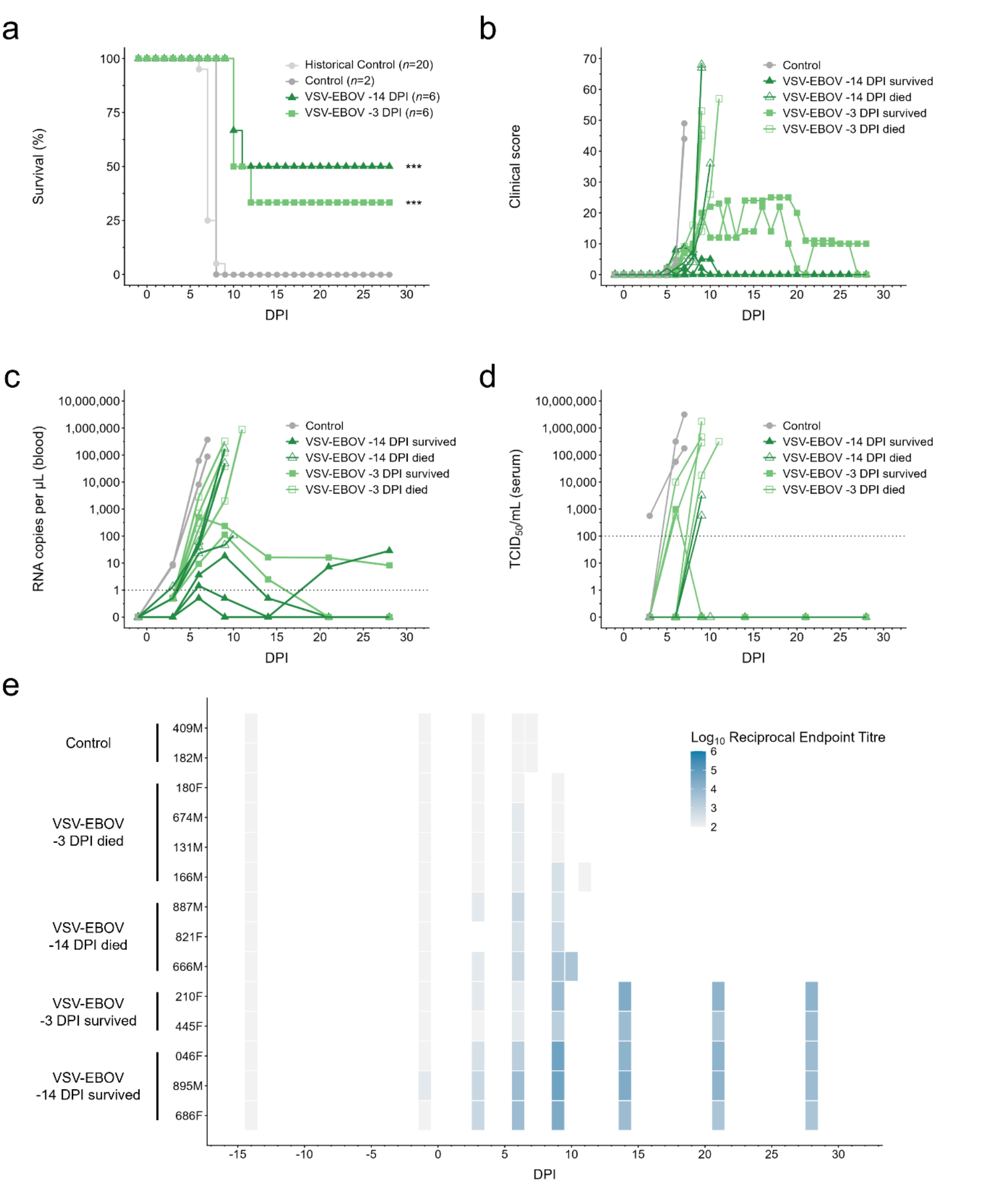
rVSV-EBOV vaccination 14 or 3 days before challenge partially protects ferrets from lethal BDBV infection. Animals were monitored for survival (a) and disease manifestation (**b**). Viral RNA levels in the blood (**c**), infectious virus titers in the serum (**d**), and BDBV GP-reactive IgG levels in the serum, expressed as reciprocal endpoint titres (**e**), were also quantified. Horizontal dashed lines indicate limit of quantification for the RT-qPCR assay (**c**) and limit of detection of the TCID_50_ assay (**d**). ***, *P* < 0.001; DPI, days post-infection.

For the non-surviving vaccinated animals, rVSV-EBOV still appeared to provide some benefit against BDBV, even when administered three days before challenge. Time to death was extended by 2 to 4 days in these animals compared to the control animals (**Fig. 1a**), and viral replication in the blood was also delayed (**Fig. 1c,d**). This delay in the time to death suggests that heterologous vaccination may extend the therapeutic window following BDBV infection, which could have important implications in patient care.

Homologous protection conferred by rVSV-EBOV has previously been associated with high levels of circulating non-neutralizing IgG^12,13^; however, the antibody threshold required to confer protection—let alone cross-protection—in humans or animals remains unknown. While none of the vaccinated animals exhibited high levels of BDBV GP-reactive IgG prior to infection, the survivors from the 14-day group appeared to mount a quicker and more robust humoral immune response than the non-survivors (**Fig. 1e**), with reciprocal endpoint titers of 1,600 – 6,400 at 6 DPI, peaking at 25,600 – 51,200 at 9 DPI. In contrast, the endpoint titers in the non-surviving animals peaked at 400 – 3,200 at the terminal time point, which was evidently neither robust enough nor early enough to protect from lethal disease. Animals vaccinated 3 days before challenge had much lower levels of BDBV GP-reactive IgG than animals vaccinated at 14 days, particularly early post-infection (**Fig. 1e**), suggesting that the partial cross-protection observed was mediated by factors beyond the humoral immune response. In NHPs, rVSV-EBOV vaccination has been shown to upregulate antiviral innate immune responses that correlate with survival following challenge with EBOV three days later^14,15^. Thus, we suspect that a potent but non-specific innate immune response to rVSV-EBOV vaccination may have delayed disease progression in some of the animals in the 3-day group long enough to mount a BDBV-specific immune response, although more work is required to assess the nature and quality of the immune response in these animals. Furthermore, differences in individual host immune responses may have also contributed to the observed variation in survival.

Overall, our findings demonstrate that rVSV-EBOV vaccination shortly before exposure can still provide partial protection against BDBV in the uniformly lethal ferret model. However, unlike our previous study where ferrets were vaccinated 28 days before challenge^9^, surviving animals in the present study experienced BVD, which was more severe when the vaccine was given closer to the time of infection. While the cross-protective efficacy of the rVSV-EBOV vaccine against BDBV in humans will ultimately be determined following clinical trials, our findings continue to suggest that it is possible and that it can occur quickly.

## METHODS

### Animal ethics and biosafety statement

Animal work was carried out at the Canadian Science Centre for Human and Animal Health (CSCHAH), National Microbiology Laboratory of the Public Health Agency of Canada in Winnipeg, Manitoba. An animal use protocol (#H-23-009) was approved by the CSCHAH Animal Care Committee in accordance with guidelines from the Canadian Council on Animal Care.

Work with vesicular stomatitis viruses and filoviruses was conducted in biosafety containment level 2 and 4 laboratories, respectively, at the CSCHAH in accordance with standard operating protocols.

### Viruses, cells, and virus titrations

A research-grade recombinant vesicular stomatitis virus (rVSV) with the endogenous VSV glycoprotein replaced with the EBOV variant Kikwit glycoprotein ^16^ was used as the vaccine. BDBV (identical in sequence to Bundibugyo virus/H.sapiens-tc/UGA/2007/Butalya-811250; GenBank accession # NC_014373 except for a single A insertion in the 5’ untranslated region at position 18,903) was used as the challenge virus. Vaccine and challenge virus stocks were mycoplasma negative, sequence confirmed, and stored at −80°C. Vero E6 (ATCC CRL-1586) cells were maintained and used to quantify infectious virus by median tissue culture infectious dose (TCID_50_) assays as previously described ^9^.

### Study design

Fourteen approximately 12-week-old ferrets (*Mustela putorius furo*; 8 male and 6 female), implanted with an ID and temperature transponder, were purchased from Marshall BioResources. Animals were acclimatized for seven days before study commencement. All animals were monitored at least daily and were provided food and water *ad libitum*. Prior to and following vaccination, ferrets were group housed based on sex and vaccination status. Following challenge, animals were housed in HEPA-filtered individually ventilated cages with two or three animals per cage. All invasive manipulations, such as blood collection, swab sampling, vaccination, and infection, were performed under isoflurane anesthesia.

Ferrets were randomly assigned to vaccination and control groups, with an equal number of males and females in each vaccination group; both unvaccinated control animals were male. Study personnel were not blinded with respect to group assignment. One group of six animals received a dose of 1 x 10^6^ PFU of rVSV-EBOV 14 days before challenge, while a second group of six animals received the same dose 3 days before challenge. The vaccine was diluted in 0.9% saline to a total volume of 500 µl and delivered via intramuscular (IM) injection to the right quadriceps in a single injection. Control animals (*n* = 2) received 500 µl of 0.9% saline 14 days before challenge.

On the day of challenge, animals were inoculated with a dose of 1,000 TCID_50_ of BDBV via the IM route in a total volume of 500 µl divided equally between both quadriceps. Body weight and temperature of each animal was measured daily for the 28-day period following challenge. On predetermined days (−1, 3, 6, 9, 14, 21, 28 DPI) or when an animal reached a clinical score requiring euthanasia, animals were anesthetized, given a physical examination by study personnel, and blood and nasal, oral, and rectal swabs were collected as previously described ^9^. At the end of the study, or when animals reached humane clinical endpoint, animals were put under deep anaesthesia, blood was collected by cardiac puncture, and necropsies were performed where heart, lung, liver, spleen, and kidney tissues were collected for further analyses. Blood hematology and biochemistry was assessed using VetScan HM5 hematology and VetScan VS2 chemistry analyzers (Zoetis Services LLC), respectively.

### RNA extraction and determination of viral RNA loads

Extraction of viral RNA and determination of viral loads in blood, swab supernatants, and tissues were performed as previously described ^9^. Briefly, liquid samples were lysed and inactivated using Buffer AVL (Qiagen, Cat # 19073) and 100% ethanol, while tissues were homogenized then lysed and inactivated using Buffer RLT (Qiagen, Cat # 79216) and 70% ethanol. All samples were removed from CL4 using approved protocols. RNA extractions were performed in CL2 using the MagMax Viral/Pathogen II Nucleic Acid Isolation Kit (Applied Biosystems, Cat # A48383) on a KingFisher Apex System (Thermo Scientific). RT-qPCR was performed to determine viral RNA loads of the BDBV polymerase (L) gene using TaqPath 1-Step Multiplex Master Mix (Applied Biosystems, Cat # A28523) on a QuantStudio 5 Real-time PCR System (Applied Biosystems) and analyzed using the QuantStudio Design & Analysis Software v1.5.3 (Applied Biosystems). Thresholds were determined automatically by the instrument’s software based on a standard curve made from serially diluted *in vitro* transcribed RNA included on each assay plate, manually confirmed, and applied to each sample to determine the cycle threshold (Ct) value and corresponding number of RNA copies per µL of blood or swab supernatant or per mg of tissue, as previously described ^9^. For all samples that yielded a characteristic amplification curve but had an RNA amount less than the limit of quantification (LOQ), these amounts were set as half of the LOQ and are displayed as such in all figures. For samples that yielded no amplification, the quantity is denoted as zero.

### IgG ELISAs

BDBV GP-specific IgG levels were determined in gamma-irradiated (5 Mrad) serum samples collected pre-vaccination (on −14 DPI), the day before challenge (−1 DPI), and each predetermined sampling day (i.e. 3, 6, 9, 14, 21, 28 DPI) or at the terminal timepoint. ELISAs were performed as previously described ^9^. Briefly, plates were coated with recombinant transmembrane domain-deleted BDBV GP (IBT Bioservices, Cat # 0505–015) overnight and blocked with 5% skim milk prepared in phosphate-buffered saline (PBS). Each serum sample was then serial two-fold diluted (1:200 to 1:204,800) and added to duplicate wells and incubated for 1 hour at 37°C. Plates were washed with 0.1% Tween-20 in PBS, and goat anti-ferret IgG (H+L) HRP secondary antibody (Novus Biologicals, Cat # NB7224, RRID: AB_10125078) diluted 1:10,000 in 2% milk was added. Plates were washed as above and 3,3’,5,5’-tetramethylbenzidine (TMB; Invitrogen, Cat # 002023) was added and plates were incubated in the dark for 30 minutes. Color development was stopped by adding 50 µl of 0.16 M sulfuric acid to each well. A Varioskan LUX Microplate Reader (Thermo Scientific) was used to measure the absorbance at 450 nm and 650 nm and to calculate the corrected absorbance. Positivity cut-off values were established as the mean plus three times the standard deviation of the 1:200 dilution of pre-vaccination serum collected from all ferrets. Endpoint dilution titers were determined as the highest dilution that exceeded the cut-off value.

### Quantification of cytokines

Cytokines in serum samples were quantified using the Ferret Cytokine Panel 2 13-Plex Luminex kit (Ampersand Biosciences, Cat # F107-K) according to the manufacturer’s instructions. Each sample was diluted 1:3 in sample diluent buffer and assayed in duplicate on a Luminex MAGPIX instrument. Data analysis was performed using the xPONENT software v4.2 (Luminex). The following cytokines were quantified: interferon alpha (IFN-*α*), interferon gamma (IFN-*γ*), interleukin 2 (IL-2), IL-4, IL-6, IL-8, IL-12p40, IL-12p70, IL-17, interferon gamma-induced protein 10 (IP-10; CXCL10), monocyte chemoattractant protein-1 (MCP-1; CCL2), macrophage inflammatory protein-1*β* (MIP-1*β*; CCL4), and tumour necrosis factor alpha (TNF-*α*). Data from both replicates were used to calculate the mean concentration of each cytokine. When one replicate was quantifiable but the other was below the limit of detection, the concentration was set as the limit of detection for that specific cytokine. When the concentration was below the limit of detection for both replications, the concentration is represented as half the limit of detection.

### Statistical analysis and data visualization

R v4.4.3 ^17^ was used to perform data manipulation, statistical analysis, and data visualization. A *P* value < 0.05 was considered as significant for all tests. To evaluate differences in survival between vaccinated and control animals, log-rank tests with Holm-Bonferroni correction for multiple comparisons were performed using the survdiff function in the survival package v3.8-11 ^18^. Differences were assessed among the two vaccine groups and a control group comprised of the 2 control animals from the present study and 20 historical controls that were inoculated via the same route and with the same dose of BDBV. Additional R packages used included ggtext v0.1.2 ^19^, patchwork v1.3.2 ^20^, rstatix v0.7.3 ^21^, scales v1.4.0 ^22^, and those belonging to the tidyverse v2.0.0 ^23^ suite.

## ACKNOWLEDGEMENTS

We thank the Veterinary Technical Services team at the National Microbiology Laboratory (NML) for animal care in CL2 and technical assistance.

## FUNDING

This work was funded by the Public Health Agency of Canada (PHAC).

## COMPETING INTERESTS

The authors declare no competing interests.

## DATA AVAILABILITY

Source data are provided with this paper.

## AUTHOR CONTRIBUTIONS

Conceptualization: WC, JW, LB

Data curation: WC, JW, GL, SJM

Formal analysis: JW, WC

Funding acquisition: LB

Investigation: WC, JW, GL, SJM, DL, KT, KA, LB

Methodology: JW, WC, GL,

Project administration: WC, JW, LB

Resources: LB

Software: JW Supervision: LB

Visualization: JW

Writing - original draft: JW

Writing - review & editing: JW, WC, GL, SJM, DL, KT, KA, LB

---

**Extended Data Fig. 1.**
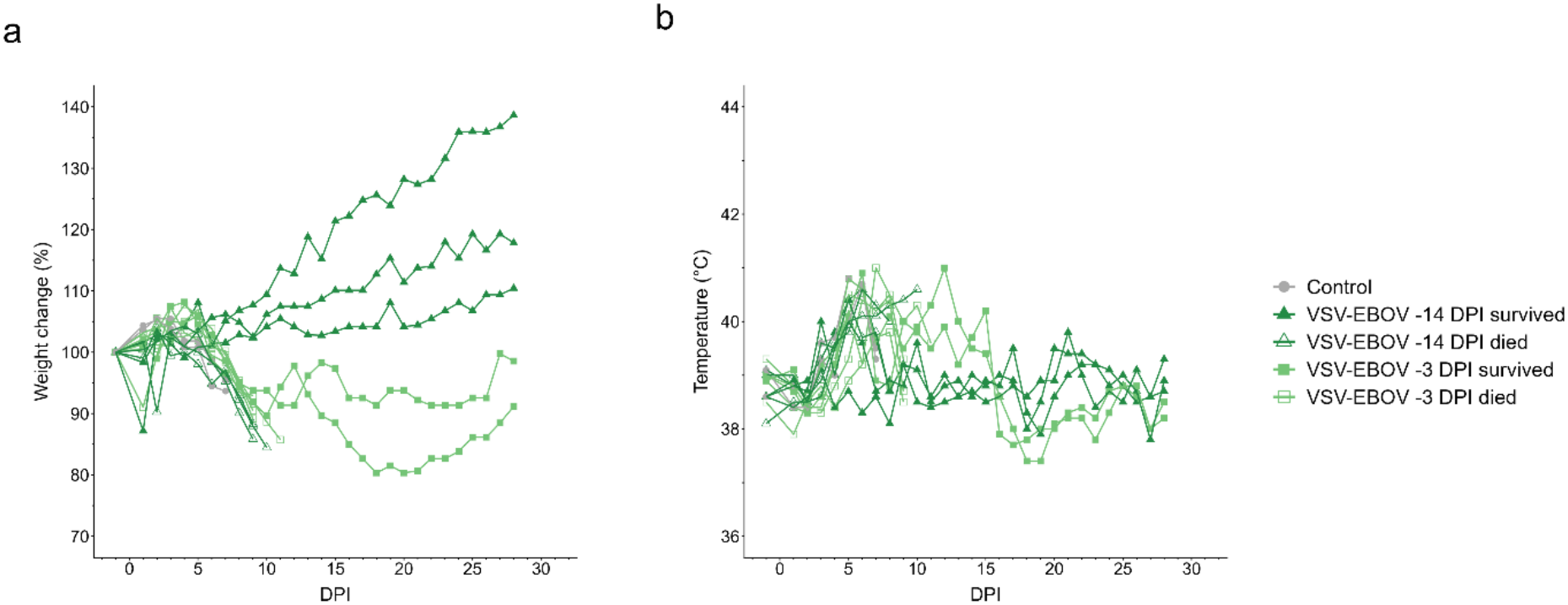
Weight change and body temperature in vaccinated and control ferrets. Post-challenge, the weight and temperature of animals were monitored daily. DPI, days post-infection.

**Extended Data Fig. 2.**
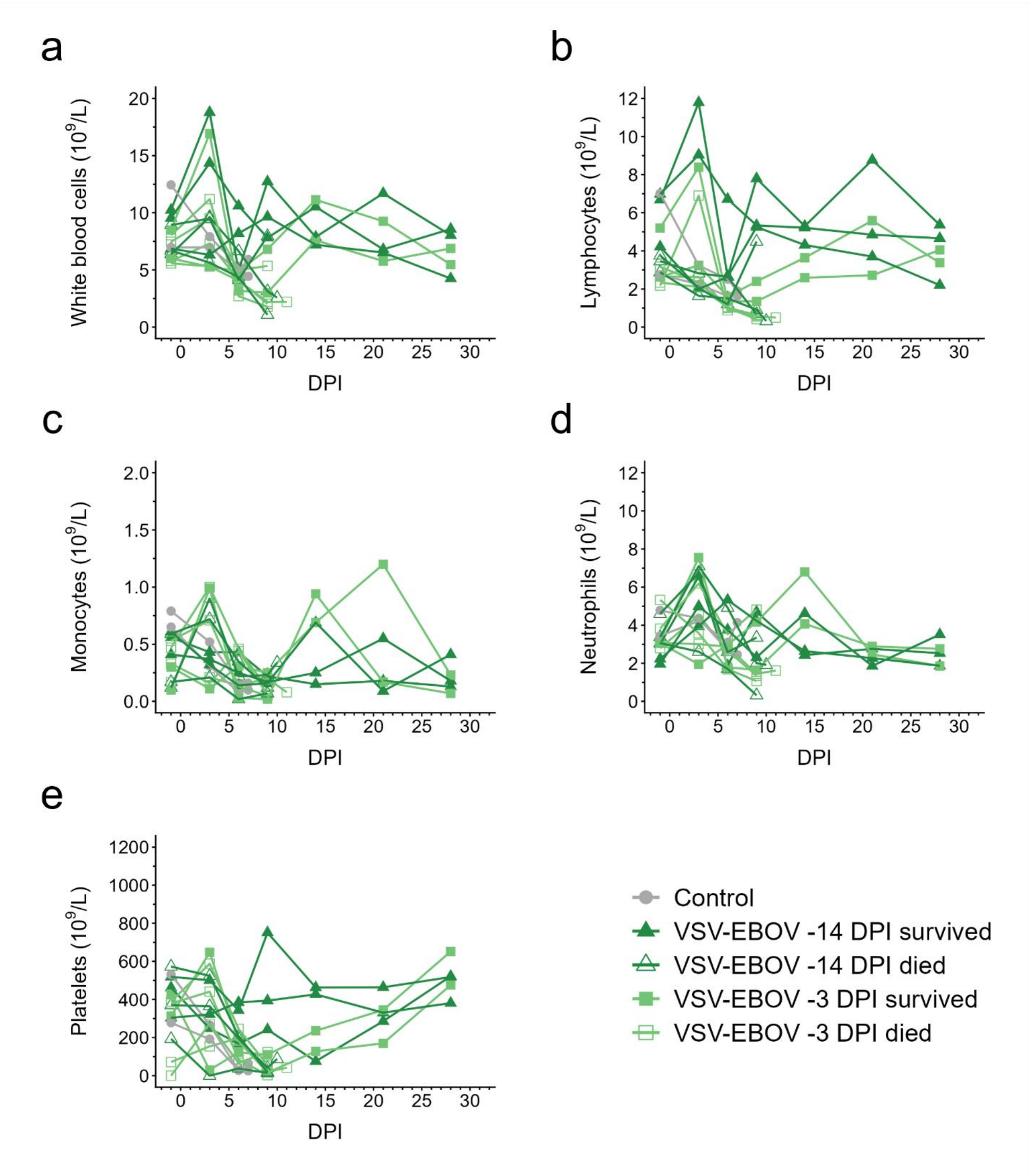
Complete blood cell counts in all ferrets. White blood cells (**a**), lymphocytes (**b**), monocytes (**c**), neutrophils (**d**), and platelets (**e**) were enumerated in the blood of all ferrets after BDBV inoculation. DPI, days post-infection.

**Extended Data Fig. 3.**
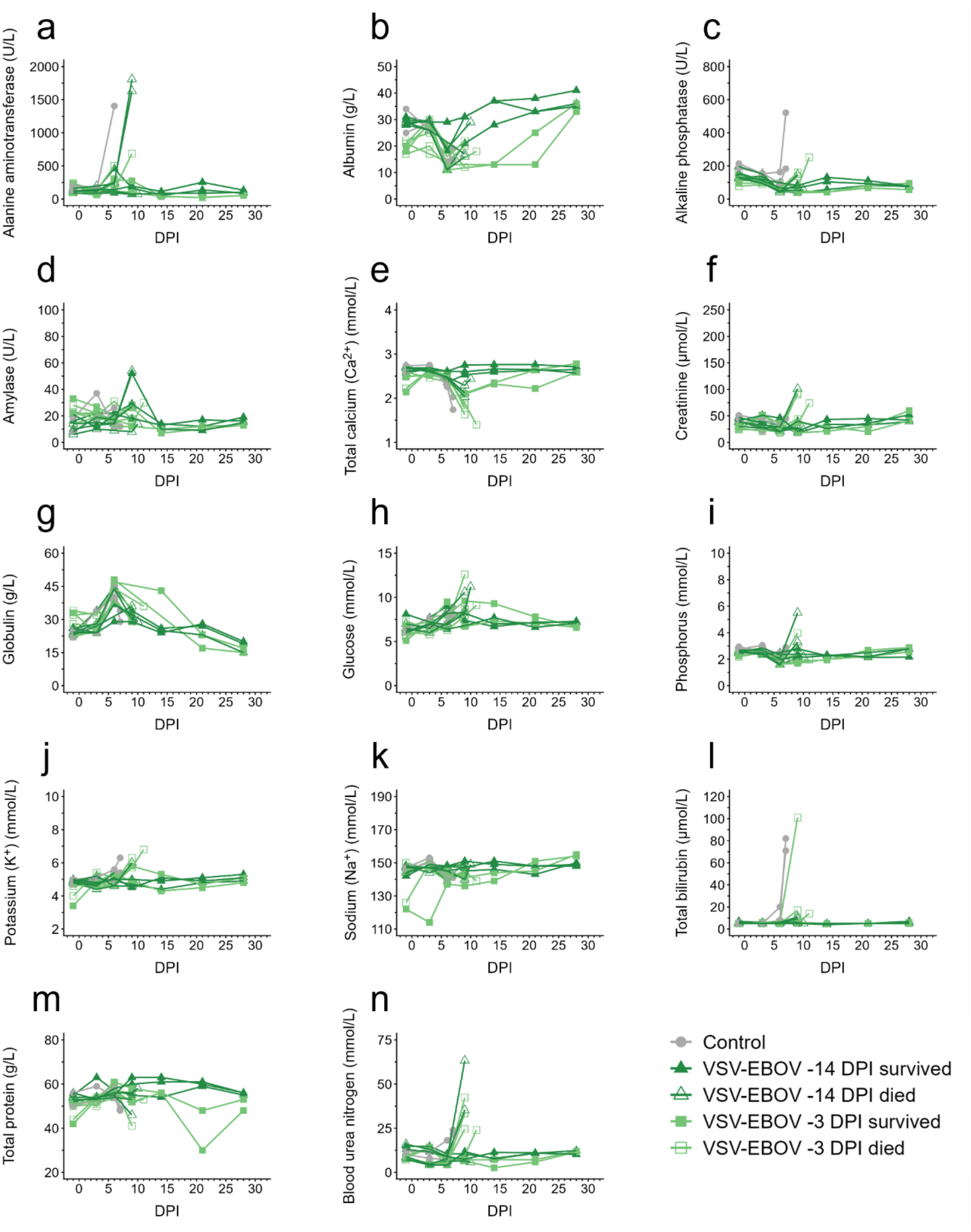
Blood biochemistry parameters in all ferrets. Alanine aminotransferase (**a**), albumin (**b**), alkaline phosphatase (**c**), amylase (**d**), total calcium (**e**), creatinine (**f**), globulin (**g**), glucose (**h**), phosphorus (**i**), potassium (**j**), sodium (**k**), total bilirubin (**l**), total protein (**m**), and blood urea nitrogen (**n**) levels were assessed in the blood of all ferrets after BDBV inoculation. DPI, days post-infection.

**Extended Data Fig. 4.**
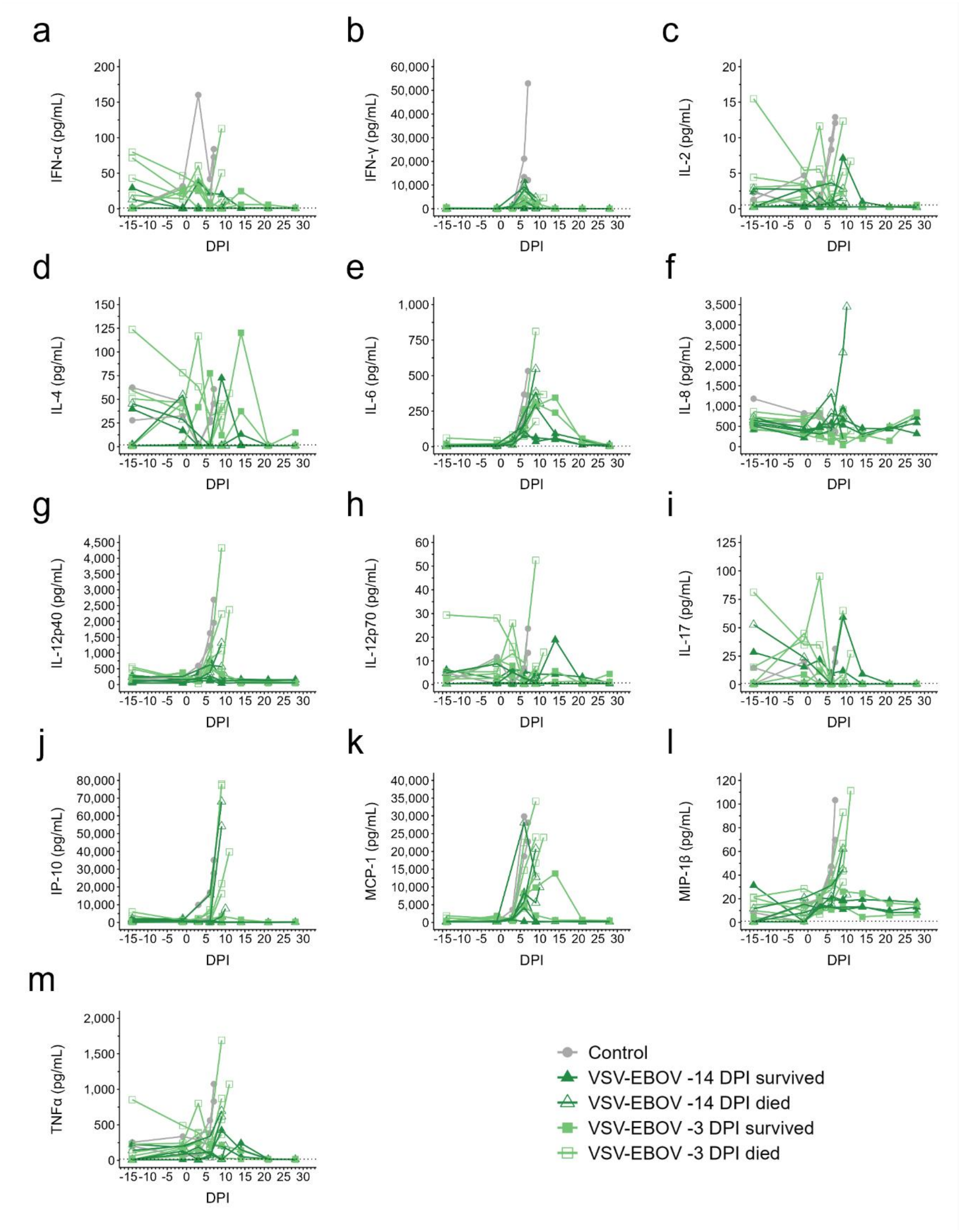
Cytokine responses in vaccinated and unvaccinated ferrets. IFN-α (**a**), IFN-γ (**b**), IL-2 (**c**), IL-4 (**d**), IL-6 (**e**), IL-8 (**f**), IL-12p40 (**g**), IL-12p70 (**h**), IL-17 (**i**), IP-10 (CXCL10) (**j**), MCP-1 (CCL2) (**k**), MIP-1β (CCL4) (**l**), and TNF-α (**m**) were quantified in serum samples from all animals for all time points by Luminex assay. Dashed lines indicate the lower limit of detection for analytes where concentrations in some samples were below this concentration; it is not shown for analytes where all samples had a concentration above the limit of detection. DPI, days post-infection.

**Extended Data Fig. 5.**
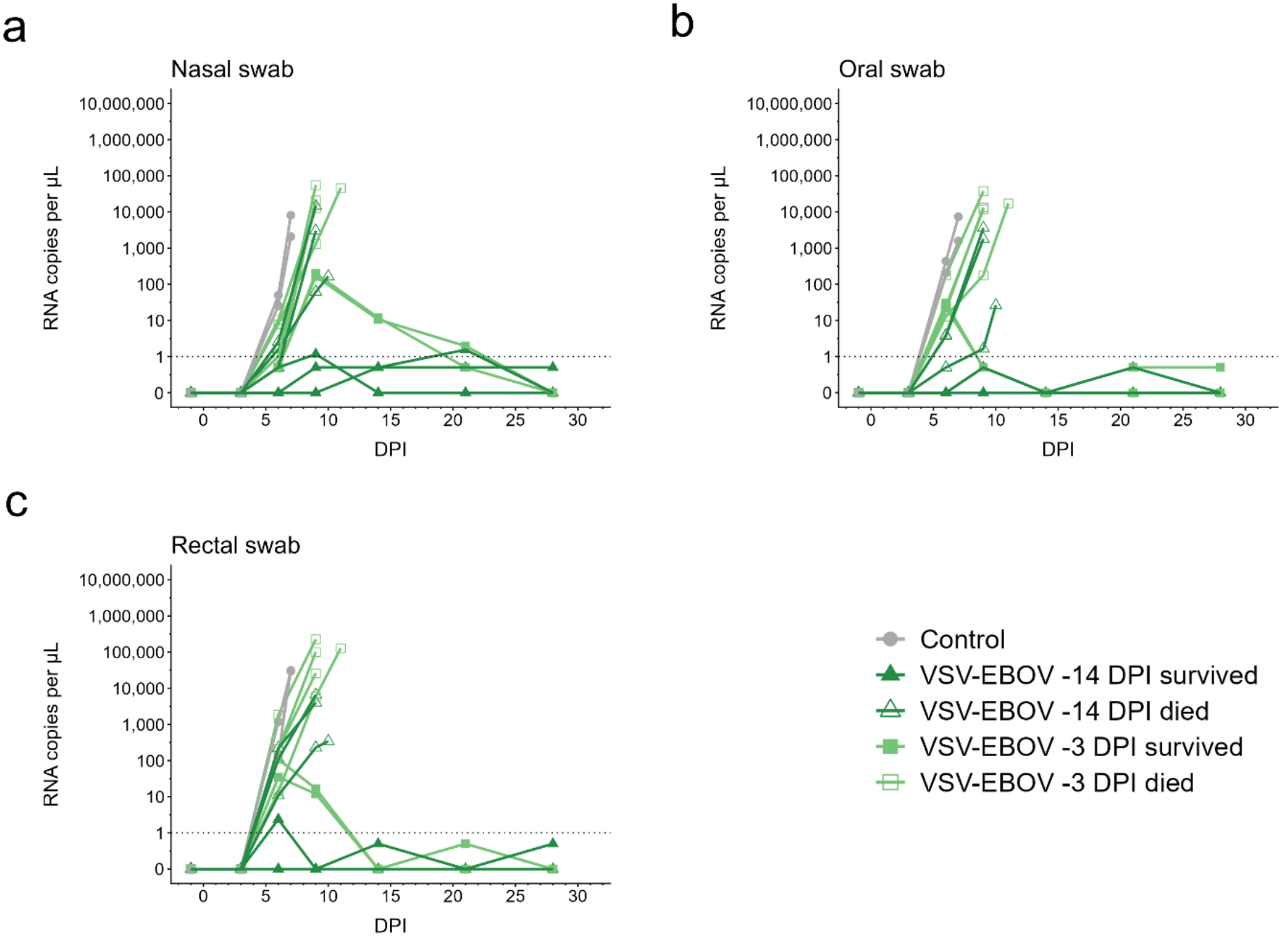
Viral RNA in swab samples. Viral RNA loads were determined in the nasal (**a**), oral (**b**), and rectal (**c**) swabs by RT-qPCR. The lower limit of detection of the assay is represented as a dashed line at 1 RNA copy per µl of swab supernatant. DPI, days post-infection.

**Extended Data Fig. 6.**
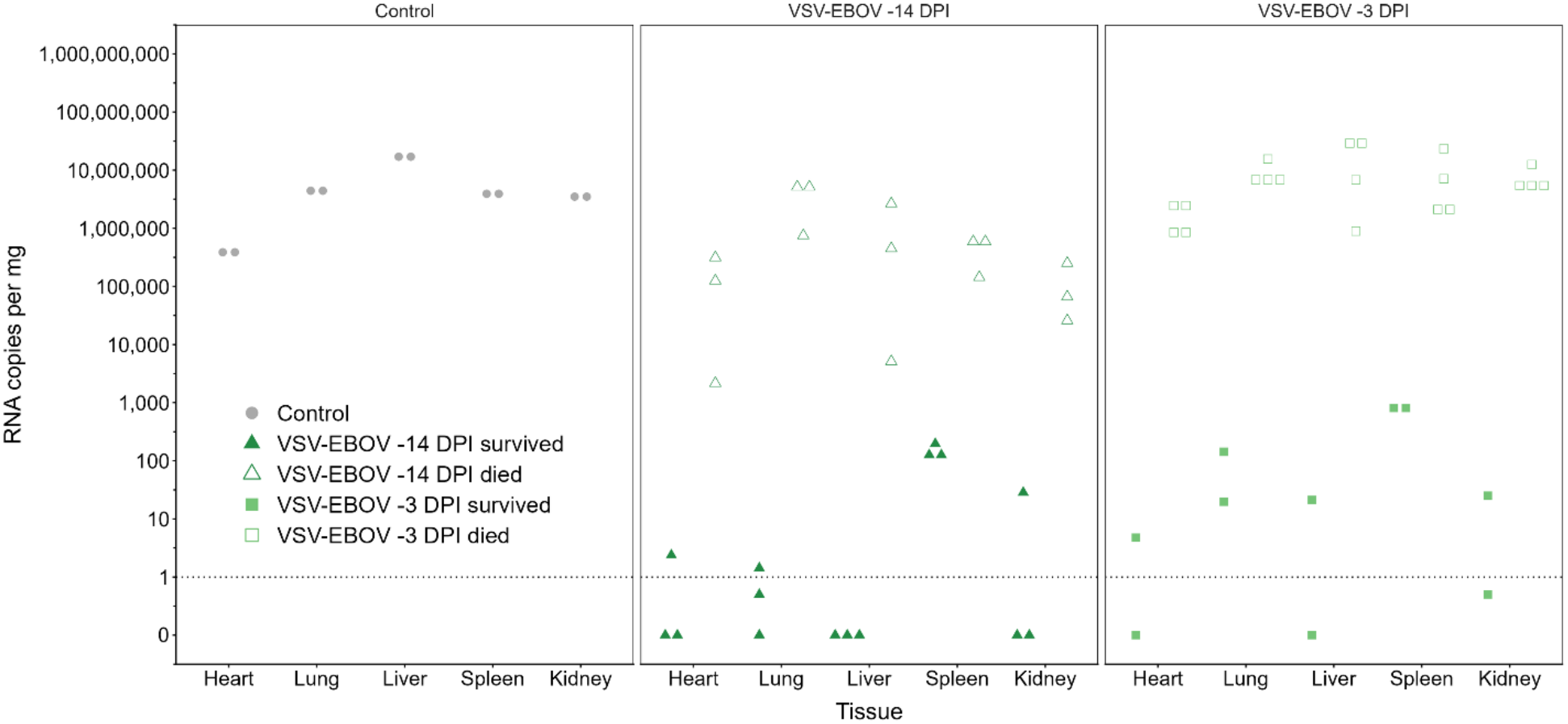
Viral RNA in tissue samples. Viral RNA loads were determined in heart, lung, liver, spleen, and kidney samples by RT-qPCR. The lower limit of detection of the assay is represented as a dashed line at 1 RNA copy per mg of tissue. DPI, days post-infection.

## Notes

### Competing Interest Statement

The authors have declared no competing interest.

